# Differential Conformational Atlas: A Framework for Integrating Experimental and AI-Generated Protein Conformational Ensembles

**DOI:** 10.64898/2026.12.27.776884

**Authors:** Maria Milanesi, Toni Giorgino, Andrea Manconi, Marialuisa Lavitrano

**Affiliations:** Institute for Biomedical Technologies, National Research Council (ITB-CNR), Milan, Italy; Institute of Biophysics, National Research Council (IBF-CNR), Milan, Italy; School of Medicine and Surgery, University of Milano-Bicocca, Monza, Italy

**Keywords:** Protein conformational ensembles, Artificial intelligence, Protein dynamics, Conformational landscape, Structural bioinformatics

## Abstract

Recent advances in artificial intelligence have enabled protein structure prediction to move beyond single static conformations towards the generation of conformational ensembles. However, the rapidly increasing number of available methods highlights the need for standardized approaches to analyse, compare and interpret their outputs. Here, we present the Conformational Atlas, a modular computational workflow that integrates experimentally determined protein structures with AI-generated conformational ensembles within a common analytical framework. Starting from a protein sequence, the workflow automatically retrieves and annotates structures available in the Protein Data Bank, identifies representative experimental conformational states, and characterises structural variability and similarity across ensembles. Interactive low-dimensional representations enable the exploration of the conformational landscape and its relationship with individual three-dimensional structures. The workflow is illustrated using adenylate kinase from *Escherichia coli* as a case study, comparing ensembles generated using AlphaFlow, ESMFlow, BioEmu, BioEmu2 and Boltz-2. The analysis reveals substantial differences in the conformational space explored by these methods and illustrates how the inclusion of ligands and protein–ligand contact constraints influences the generated conformational ensembles. By providing a standardized and extensible framework, the Conformational Atlas facilitates both the comparative assessment of emerging ensemble generation methods and the investigation of protein conformational diversity, with potential applications in the study of ligand-induced conformational changes and structure-based drug discovery.

## Introduction

Protein function is intimately linked not only to three-dimensional structure but also to conformational dynamics. Proteins exist as ensembles of interconverting conformations, and their ability to explore different structural states is fundamental to biological processes such as enzymatic catalysis, molecular recognition, signal transduction and allosteric regulation. A comprehensive understanding of protein function therefore requires moving beyond the description of individual structures towards the characterization of their conformational landscapes (1).

Molecular dynamics (MD) simulations have traditionally represented one of the most powerful computational approaches for investigating protein conformational dynamics at atomic resolution. However, the computational cost associated with extensive conformational sampling, particularly for large and complex biomolecular systems, can limit their application to large-scale investigations (2).

Recent advances in artificial intelligence (AI) have opened new opportunities in this field. The development of AlphaFold2 represented a major advance in structural biology, enabling highly accurate protein structure prediction from amino acid sequences (3). However, despite its remarkable performance, AlphaFold2 was primarily designed to predict individual protein structures rather than to characterize their conformational heterogeneity. Subsequent studies demonstrated that modifications of the input multiple sequence alignment (MSA), including subsampling, sequence clustering and masking, could promote the prediction of alternative conformational states (4–6).

More recently, the development of generative AI models specifically designed for protein conformational sampling has marked a transition from single-structure prediction towards ensemble generation. AlphaFlow and ESMFlow exploit flow-matching approaches to generate conformational ensembles, learning structural variability from experimental structures or molecular dynamics simulations (7). BioEmu further extends this concept by aiming to approximate the equilibrium distribution of protein conformations, providing a computationally efficient approach to sampling protein structural heterogeneity (8).

In parallel, models such as AlphaFold3 and Boltz-2 have extended AI-based structural modelling to heterogeneous biomolecular complexes, including proteins, nucleic acids and small molecules (9, 10). The recent release of BioEmu2 has further expanded the scope of generative ensemble modelling to multicomponent biomolecular systems, including ligand-bound proteins (11).

The rapid evolution of these methodologies, together with differences in their architectures, training datasets and sampling objectives, raises important questions regarding the interpretation and comparability of the generated ensembles. In particular, different models may explore distinct regions of the conformational space and reproduce experimentally observed structural states to different extents. Recent comparative studies have highlighted substantial differences between AI-generated conformational distributions, emphasizing the need for systematic characterization and careful interpretation of these ensembles (12, 13).

An important resource for addressing these questions is the Protein Data Bank (PDB), which contains experimentally determined structures of proteins obtained under a variety of conditions, including different ligand-binding, oligomerization and functional states (14). Collectively, these structures provide valuable information about experimentally observed conformational variability. Recent computational frameworks, such as DANCE and EnsembleFlex, have demonstrated the potential of systematically collecting and analysing experimental structural ensembles to characterize protein conformational heterogeneity (15, 16). Although these collections do not necessarily provide a comprehensive or thermodynamically representative description of protein conformational landscapes, they constitute a valuable experimental reference for the interpretation of computationally generated ensembles. Here, we present a modular and automated computational pipeline for the integrated analysis of experimentally determined protein structures and AI-generated conformational ensembles. Starting from a protein sequence, the pipeline enables the systematic retrieval, curation and annotation of available experimental structures, the generation of conformational ensembles using different AI-based approaches, and their comparative analysis within a common structural framework.

By combining structural alignment, dimensionality reduction and quantitative ensemble comparison, the pipeline provides an integrated representation of the protein conformational landscape, allowing the identification of experimentally observed conformational states, the characterization of the regions explored by different generative models, and the assessment of their conformational overlap and complementarity. The proposed framework is designed with a dual objective: on the one hand, to provide a standardized and extensible environment for the comparative evaluation of existing and emerging ensemble generation methodologies; on the other hand, to support the investigation of protein conformational diversity by integrating experimental knowledge with newly generated structural information. Ultimately, this approach aims to facilitate the transition from individual protein structure prediction towards a more comprehensive, ensemble-based description of protein structure and function.

## Results

We developed a modular computational workflow that combines the experimental structural information available for a protein of interest with conformational ensembles generated by different AI-based methods. The workflow produces a protein-specific conformational atlas in which experimentally determined structures retrieved from the RCSB Protein Data Bank and computationally generated conformations can be examined within a common structural representation. The output comprises an annotated experimental catalogue, reference conformational states, comparative ensemble maps, quantitative structural descriptors and interactive visualisations (Fig. 1). Rather than relying on a single measure of model performance, the framework provides complementary perspectives on the extent, distribution and structural characteristics of the conformational space explored by each model. To illustrate the different functionalities of the pipeline, we applied it to adenylate kinase (AdK) from *Escherichia coli* (UniProt accession P69441, 214 amino acids). AdK catalyses the reversible transfer of a phosphoryl group between ATP and AMP. Its catalytic cycle is associated with large conformational changes involving the nucleotide monophosphate-binding (NMP) and ATP-binding (LID) domains, which move relative to a more stable CORE domain. The availability of experimental structures capturing distinct conformational states makes AdK a suitable case study for investigating the extent to which AI-generated ensembles reproduce experimentally observed structural diversity (17–19).

**Fig. 1.**
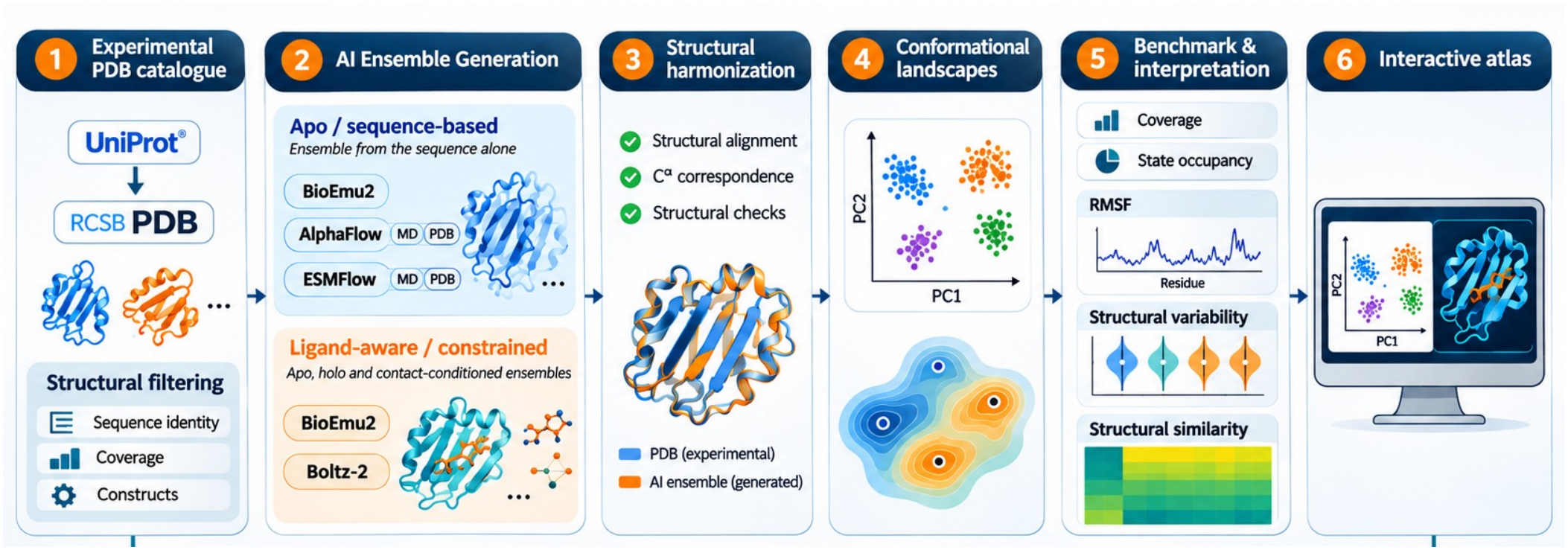
Overview of the Conformational Atlas workflow: (1) retrieval and curation of experimental PDB structures; (2) AI-based ensemble generation under ligand-free and ligand-bound conditions; (3) structural alignment, residue mapping and quality control; (4) construction of low-dimensional conformational maps; (5) comparative structural characterisation; and (6) interactive exploration of the conformational landscape and individual structures. Structures and plots are schematic.

In addition to the experimental structures, we analysed ensembles generated using AlphaFlow and ESMFlow (both the MD- and PDB-trained variants), BioEmu, BioEmu2 and Boltz-2. For BioEmu2 and Boltz-2, we also included ensembles generated in the presence of the inhibitor bis(adenosine)-5’-pentaphosphate (AP5A; PDB chemical component code AP5), both with (C) and without (U) explicit inter-molecular contact constraints. The resulting eleven AI-generated ensembles were analysed using the same structural descriptors as the experimental ensemble.

### Experimental structure catalogue

Starting from the UniProt accession, the pipeline automatically retrieved 31 PDB entries containing structures of *E. coli* AdK, corresponding to 59 candidate protein chains after catalogue filtering. This catalogue associates deposited structures with sequence and structural metadata, including information on experimentally observed ligands and sequence differences where available. It constitutes a starting point for the systematic analysis of the experimentally accessible conformational space.

To limit the overrepresentation of entries containing multiple equivalent chains, one representative chain per PDB entry was retained for downstream analysis. All 31 entries shared a set of 187 mapped C*α* positions (87.4% of the UniProt sequence). Table 1 lists all 31 PDB entries, grouped according to the experimentally derived structural clusters described below.

**Table 1.**
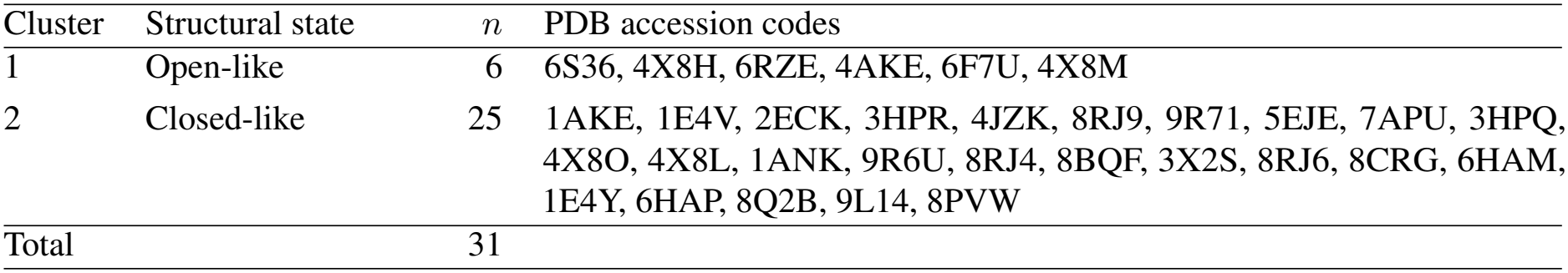
Experimental PDB entries retrieved and retained for *E. coli* adenylate kinase (UniProt P69441). Each entry contributes one representative chain. The conformational classification was obtained from experimental structures without using ligand or functional-state annotations. The terms open-like and closed-like describe structural resemblance and do not imply a particular ligand-binding or mutational status.

| Cluster | Structural state | *n* | PDB accession codes |
|---|---|---|---|
| 1 | Open-like | 6 | 6S36, 4X8H, 6RZE, 4AKE, 6F7U, 4X8M |
| 2 | Closed-like | 25 | 1AKE, 1E4V, 2ECK, 3HPR, 4JZK, 8RJ9, 9R71, 5EJE, 7APU, 3HPQ, 4X8O, 4X8L, 1ANK, 9R6U, 8RJ4, 8BQF, 3X2S, 8RJ6, 8CRG, 6HAM, 1E4Y, 6HAP, 8Q2B, 9L14, 8PVW |
| Total |  | 31 |  |

### Identification of experimental conformational states and reference medoids

Pairwise structural similarity between experimental conformations and between generated conformations and experimental references was quantified using TM-align (20). Pairwise C*α* RMSDs were calculated following optimal least-squares superposition of corresponding residues. Clustering of the experimental structures identified two main conformational groups, comprising six and 25 PDB entries, respectively. Their structural interpretation is consistent with the well-characterised open and closed conformations of AdK: cluster 1 includes the unliganded open structure 4AKE, whereas cluster 2 includes the AP5A-bound closed structure 1AKE (17, 18). The identification of these groups from structural information alone illustrates how the pipeline can recover biologically relevant conformational states without requiring their prior annotation.

For each cluster, an experimentally determined structure was selected as its medoid, providing a representative of the observed conformational group. The medoids are provisionally identified as 6S36 for the open-like cluster and 1AKE for the closed-like cluster. The former is a deposited R119K AdK variant (21), illustrating that the structural catalogue may include sequence variants as well as wild-type entries. Medoids provide common structural references for the subsequent comparison of the generated ensembles and for identifying the regions that undergo the largest conformational rearrangements between the two states. A side-by-side comparison of the two reference conformations illustrates the large-scale rearrangements of the NMP and LID domains relative to the CORE (Fig. 2). The cluster sizes reflect the composition of the available PDB dataset rather than the relative thermodynamic populations of the two states.

**Fig. 2.**
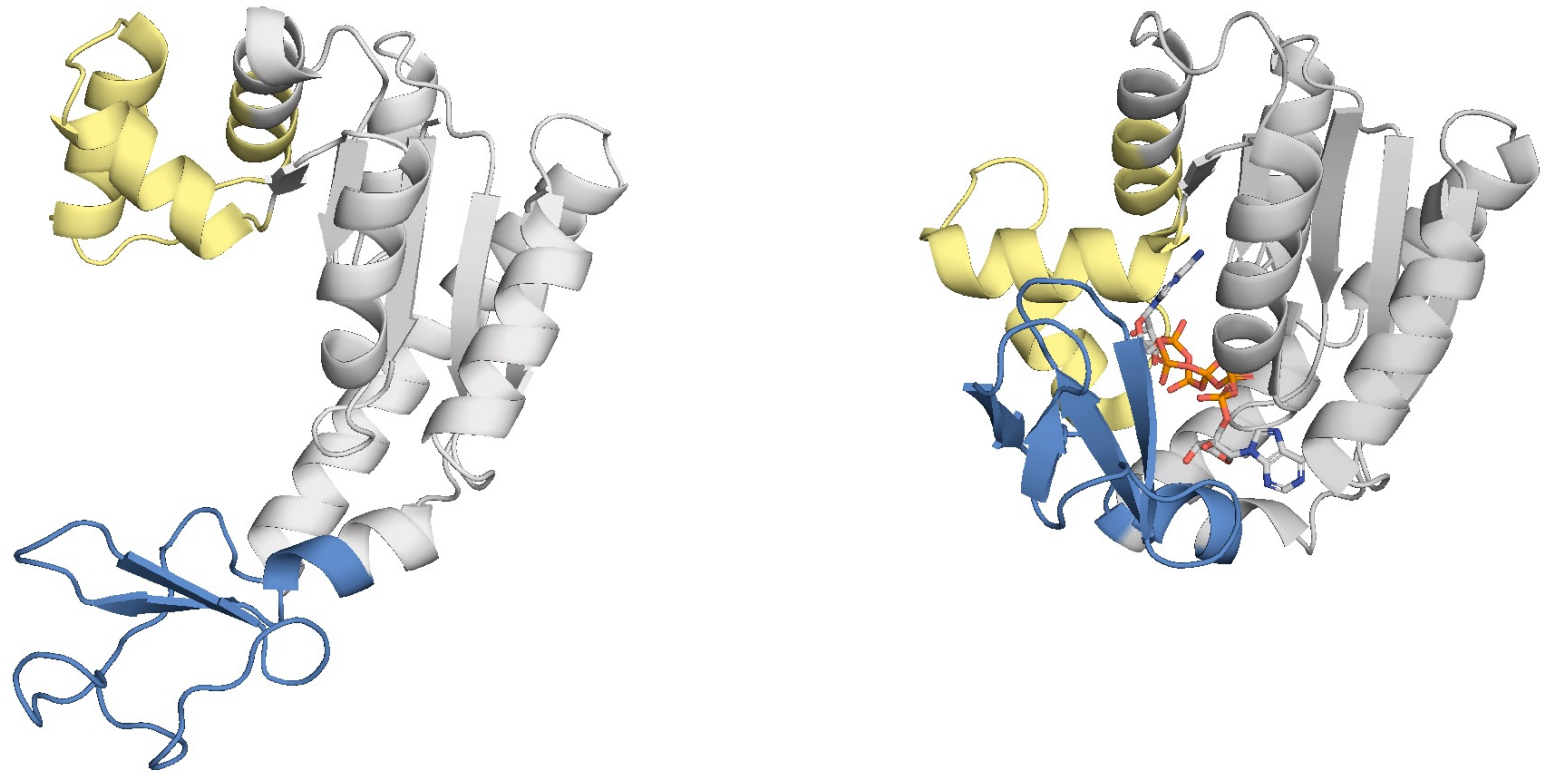
Experimental reference medoids of *E. coli* adenylate kinase identified by structural clustering. The open-like (PDB 6S36, left) and closed-like (PDB 1AKE, right) conformations are shown in cartoon representation. The CORE domain is shown in grey, while the two mobile domains (NMP and LID) are highlighted in yellow and blue. The AP5A inhibitor in the closed-like conformation is shown as sticks.

### Comparative structural characterisation of experimental and AI-generated ensembles

The pipeline automatically provides complementary descriptors of the structural diversity within each ensemble, its residue-level variability, and its similarity to experimentally determined conformations (Fig. 3).

**Fig. 3.**
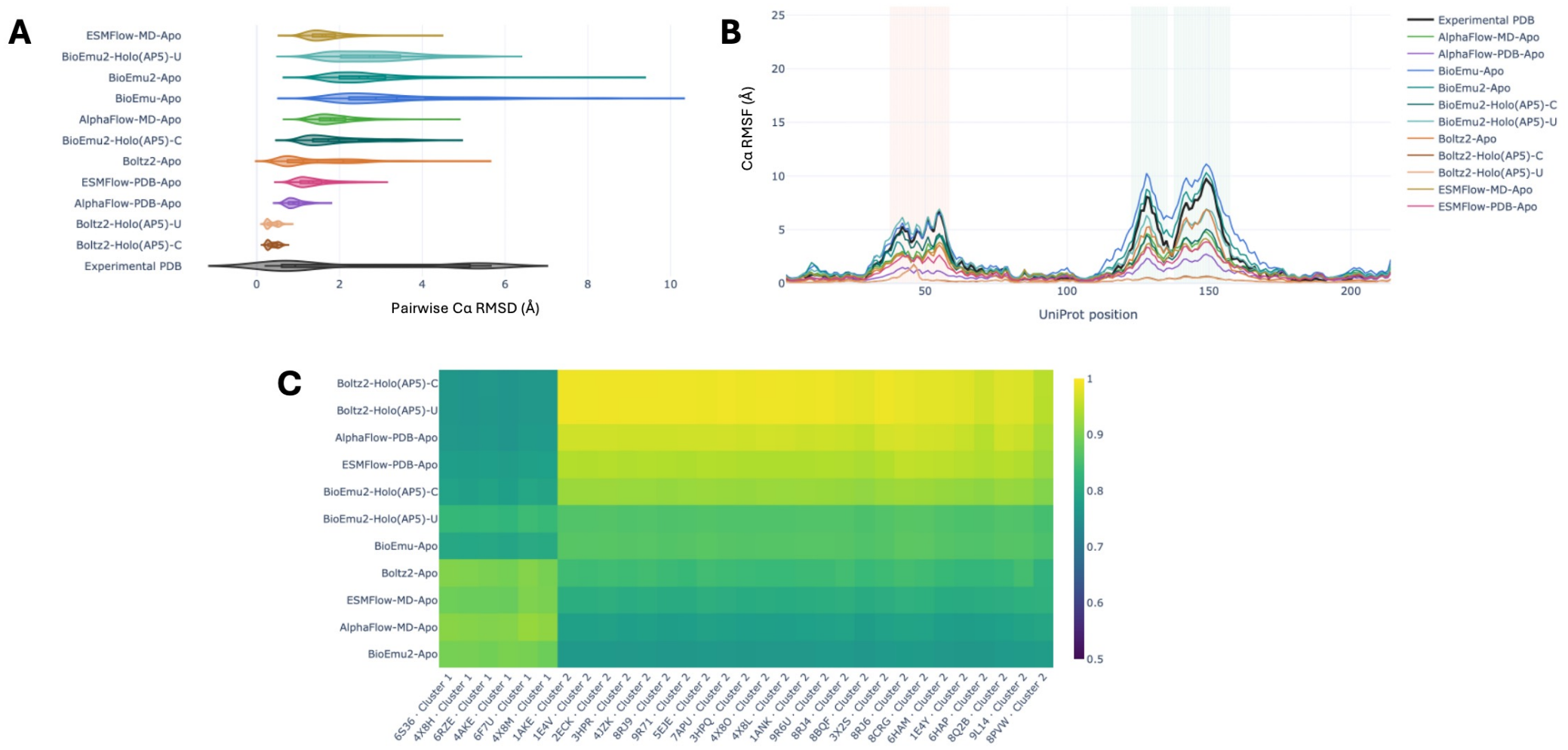
Automated comparative characterisation of experimental and AI-generated AdK ensembles. (A) Violin plots showing the distributions of intra-ensemble pairwise C*α* RMSD (Å). The small extension of the smoothed violin outline below zero is a visualisation artefact; RMSD values are non-negative. (B) Per-residue C*α* RMSF (Å) after alignment on a common experimental stable core, plotted against the UniProt residue position. Shaded regions indicate automatically identified mobile regions. The experimental profile is shown in black. (C) Heatmap of the mean TM-score of each generated ensemble relative to each experimental PDB structure; columns are grouped by the two experimental conformational clusters and rows correspond to generated ensembles. The displayed TM-score scale ranges from 0.5 to 1.0. MD and PDB refer to model training variants; Apo denotes ligand-free generation, whereas Holo(AP5)-C and Holo(AP5)-U indicate AP5A-bound generation with and without explicit protein–ligand contact constraints, respectively.

#### Intra-ensemble structural variability

The distribution of pairwise C*α* RMSD values provides a measure of the overall structural heterogeneity of each ensemble (Fig. 3A). The experimental ensemble exhibits a bimodal distribution, consistent with the presence of two distinct conformational groups. The lower-RMSD mode is consistent with comparisons between closely related conformations, whereas the higher-RMSD mode is consistent with comparisons between structurally distinct open-like and closed-like states.

The AI-generated ensembles show markedly different degrees of structural variability. BioEmu and BioEmu2 in the absence of ligands produce broad RMSD distributions extending beyond the range observed for most experimental comparisons. The MD-trained AlphaFlow and ESMFlow models also sample a broader range of structural differences than their respective PDB-trained variants, which are more concentrated at lower RMSD values. In the presence of AP5A, BioEmu2 with contact constraints yields a more compact distribution than its unconstrained counterpart. Both AP5A-bound Boltz-2 ensembles exhibit particularly narrow RMSD distributions, indicating limited structural diversity among the generated samples. These differences highlight that ensembles of the same protein obtained using different generators and conditioning strategies may have substantially different internal structural dispersion.

#### Residue-level structural variability

To localise the structural differences along the protein sequence, the pipeline calculates a per-residue C*α* root-mean-square fluctuation (RMSF) profile after superposition on a common stable structural core (Fig. 3B). The experimental ensemble shows pronounced peaks in the NMP-binding domain and in the LID domain, whereas the remainder of the sequence displays substantially lower variability. These regions coincide with the domains known to undergo the conformational rearrangements associated with AdK function (19).

Several AI-generated ensembles reproduce the position of the principal experimental RMSF peaks, although the amplitudes vary considerably among methods. The BioEmu apo ensemble, in particular, shows substantial variability in the LID region, in places exceeding that observed in the experimental ensemble. In contrast, the PDB-trained AlphaFlow and ESMFlow variants exhibit more limited variability, and the AP5A-bound Boltz-2 ensembles show markedly reduced dispersion across the two mobile domains. The RMSF profiles thus complement the global RMSD analysis by revealing whether generated structural diversity occurs in the same regions as experimentally observed rearrangements. Here, RMSF describes coordinate dispersion across an ensemble rather than time-dependent or equilibrium fluctuations.

#### Structural similarity to experimental conformations

To evaluate the similarity of each generated ensemble to individual PDB structures, the pipeline calculates the mean TM-score over the conformations generated by each method for each experimental reference (Fig. 3C). Grouping experimental structures by their conformational cluster reveals distinct preferences among the different generators. The AP5A-bound Boltz-2 ensembles attain particularly high similarities to the closed-like experimental structures, with mean TM-scores approaching unity for several entries, while exhibiting lower similarities to the open-like cluster. The PDB-trained AlphaFlow and ESMFlow apo ensembles, as well as the contact-constrained AP5A-bound BioEmu2 ensemble, also display preferential similarity to the closed-like group. Conversely, the MD-trained AlphaFlow and ESMFlow apo ensembles and the BioEmu2 apo ensemble show greater mean similarity to the open-like group than to the closed-like group.

These results demonstrate the complementarity of the two analyses: whereas intra-ensemble RMSD quantifies structural dispersion, the mean TM-score identifies the experimentally observed conformations to which the sampled structures are most similar. A broad ensemble is not necessarily more consistent with the experimental structures, and high mean similarity to one experimental cluster does not necessarily imply coverage of the entire conformational space. Moreover, comparisons with the AP5A-bound reference structures should be interpreted in light of the ligand and any experimentally derived contacts supplied to the conditioned models.

### Interactive low-dimensional mapping of the conformational landscape

To integrate the experimental structures and AI-generated conformations into a common visual framework, the pipeline generates interactive low-dimensional representations of their structural space. In the PCA representation shown in Fig. 4, the first two principal components account for 96.6% and 1.1% of the variance of the experimental fitting set, respectively. The two experimentally derived clusters occupy clearly distinct regions, separated primarily along the first principal component, which captures the dominant structural difference between the open-like and closed-like conformations.

**Fig. 4.**
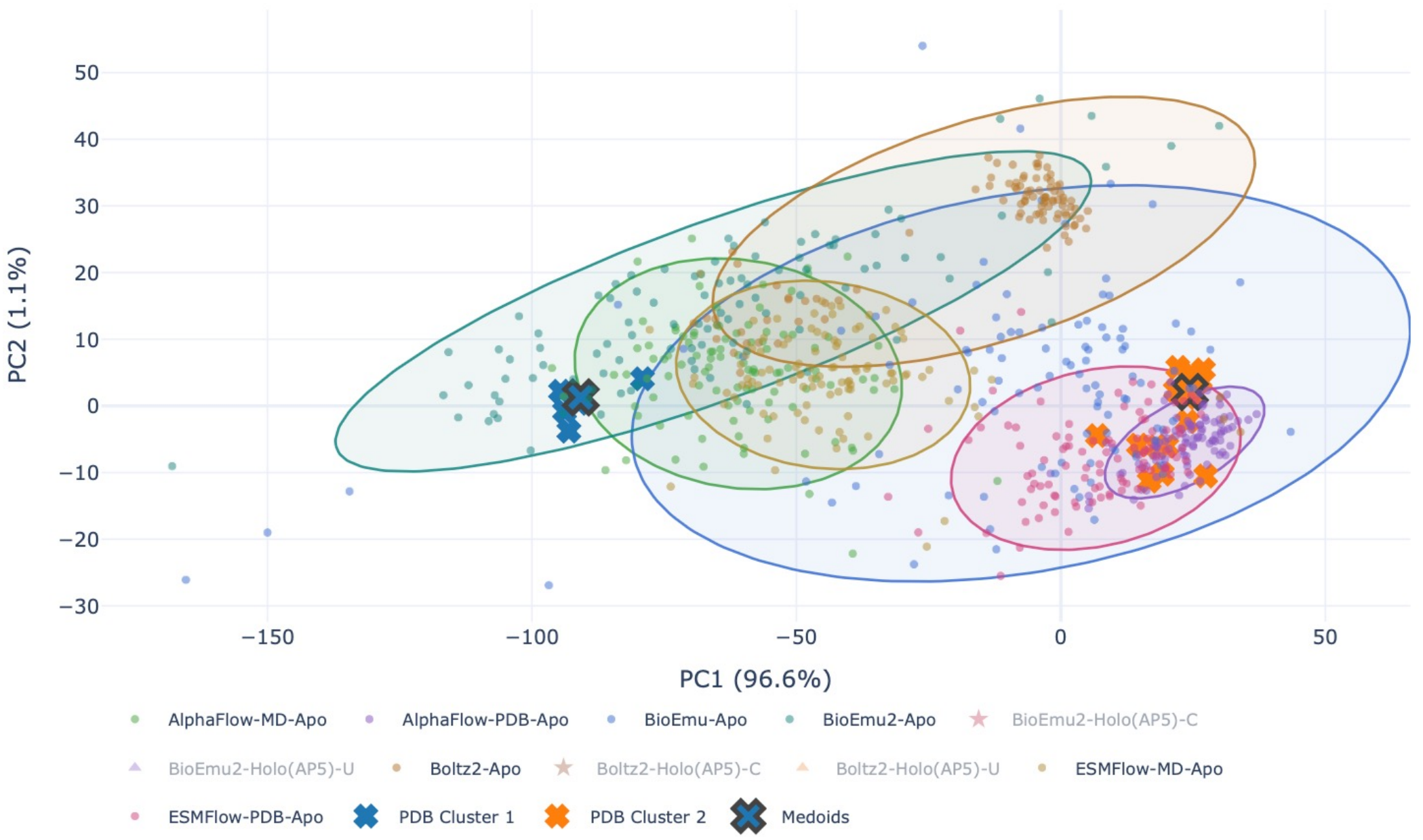
Experimentally defined conformational landscape of AdK. PCA was fitted to the aligned Cartesian C*α* coordinates of the experimental structures; ligand-free AI-generated conformations were projected onto the first two principal components, accounting for 96.6% and 1.1% of the variance of the experimental fitting set, respectively. Coloured points represent individual generated conformations, and covariance-based ellipses summarise their spatial dispersion in the projection (90% nominal bivariate normal mass). Experimental PDB structures are represented by blue crosses (open-like cluster 1) and orange crosses (closed-like cluster 2); medoids are indicated by dark-outlined crosses. Greyed-out legend entries correspond to ligand-bound ensembles hidden in this view. The ellipses describe projected sample distributions, not thermodynamic equilibrium populations.

Projection of the ligand-free AI-generated ensembles into this experimental reference space reveals substantial differences in the regions explored by the models. The PDB-trained AlphaFlow and ESMFlow ensembles are concentrated predominantly around the closed-like experimental cluster, whereas their MD-trained counterparts populate more intermediate regions and extend towards the open-like cluster. The BioEmu2 apo ensemble also spans the open-like and intermediate regions, while BioEmu apo samples a broad region encompassing the vicinity of the closed-like cluster and extending beyond the range occupied by the experimental structures. Most Boltz-2 apo conformations form a relatively compact group displaced along the second principal component, occupying a region distinct from the main experimental clusters in this representation.

The interactive atlas allows the user to toggle individual generated ensembles, inspect the experimental reference structures and medoids, and relate the position of individual conformations in the low-dimensional map to their three-dimensional structures. This representation complements the scalar similarity and variability measures by making it possible to distinguish ensembles concentrated near experimentally observed states from those spanning intermediate or experimentally unexplored regions. Such regions can provide candidates for further structural or functional investigation, although their occupation by generated structures does not establish their physical accessibility or thermodynamic stability.

The interactive atlas also enables direct comparison of conformational ensembles generated under different ligand-binding and conditioning scenarios within the same conformational space. As illustrated for BioEmu2 (Fig. 5), the apo ensemble predominantly explores the open-like and intermediate regions of the conformational landscape. In the presence of AP5A, the unconstrained ensemble shifts towards the experimentally observed closed-like conformations, while retaining partial overlap with the apo ensemble. The introduction of experimentally derived protein–ligand contact constraints results in a more concentrated projected distribution around the closed-like experimental state. This functionality allows users to investigate how the inclusion of ligands and structural constraints influences the conformational space explored by generative models.

**Fig. 5.**
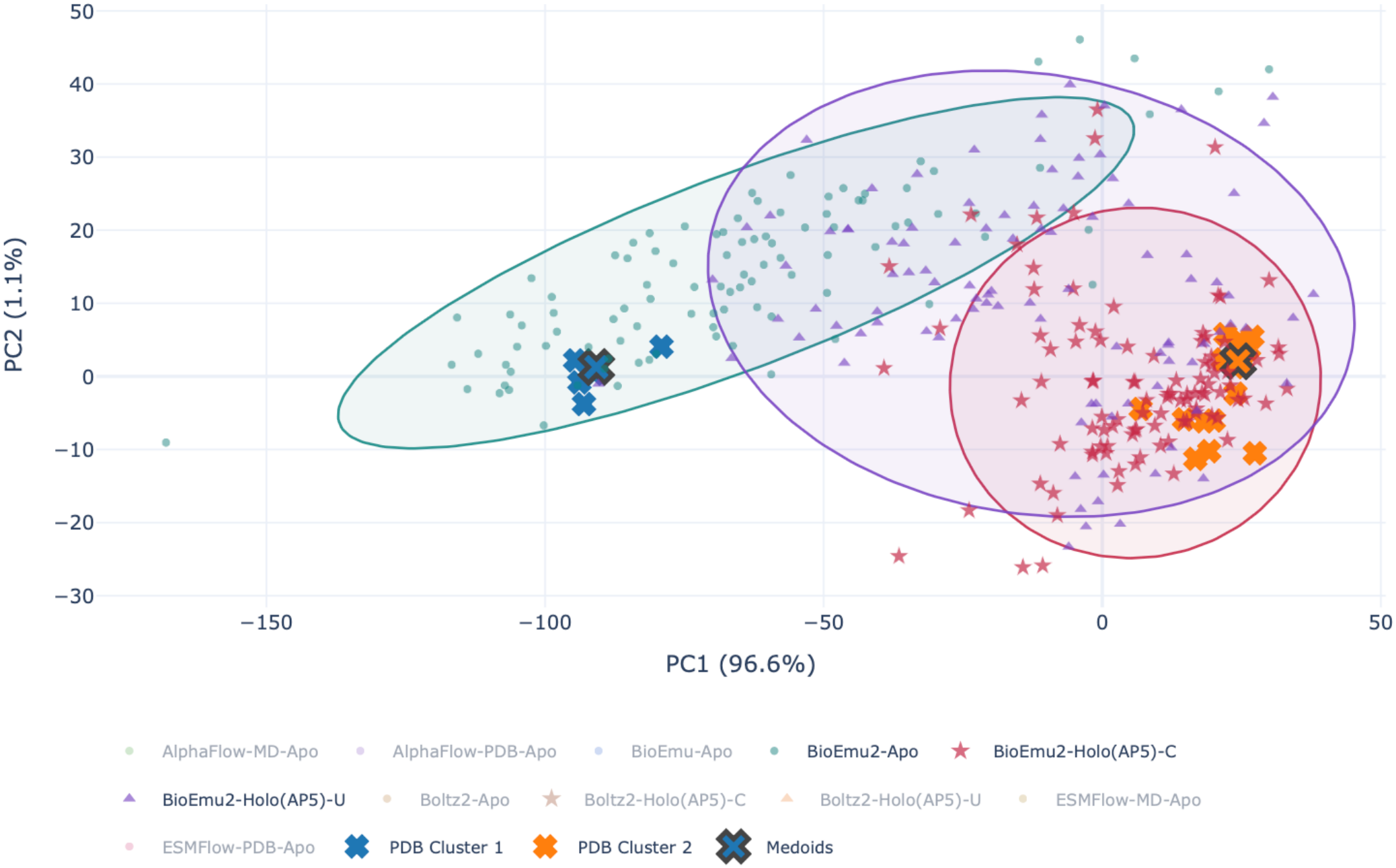
Comparison of BioEmu2 ensembles generated under different ligand-binding and conditioning scenarios. The ligand-free ensemble (Apo, teal circles), the AP5A-bound ensemble without explicit protein–ligand contact constraints (Holo(AP5)-U, purple triangles), and the AP5A-bound ensemble with contact constraints (Holo(AP5)-C, red stars) are projected onto the same experimentally defined Cartesian C*α* PCA space. Covariance-based ellipses summarise the dispersion of the generated conformations (90% nominal bivariate normal mass). The open-like and closed-like experimental clusters are shown as blue and orange crosses, respectively, and their medoids are highlighted by dark outlines. All other generated ensembles are hidden in this view. The comparison illustrates the differences in the projected conformational space associated with ligand inclusion and the addition of explicit contact information.

## Materials and Methods

### Overview of the computational workflow

The Conformational Atlas was implemented as a modular collection of Python-based Jupyter notebooks. For a given target protein, a UniProt accession defines the reference amino acid sequence and residue numbering. The workflow comprises the retrieval and curation of experimental structures, the generation and integration of AI-based conformational ensembles, the identification of experimentally observed conformational states, and the comparative analysis and interactive visualisation of the resulting conformations. All structural analyses are performed on the target protein chain, including when conformations are generated in the presence of additional molecular components.

#### Retrieval and curation of experimental structures

The reference amino acid sequence was retrieved from the UniProt Knowledgebase (22) and saved in FASTA format. Experimentally determined structures were identified through sequence-based queries to the RCSB PDB Search API (14), restricted to polymer entities. An initial sequence identity threshold of 80% was used to retrieve potentially relevant entries. The associated entry and polymer-entity metadata and structural coordinates were retrieved through the RCSB PDB Data API and downloaded in mmCIF format.

Deposited polymer sequences were aligned to the UniProt reference using the global pairwise alignment implementation in Biopython (23), with the BLOSUM62 substitution matrix (24), a gap-opening penalty of 10, a gap-extension penalty of 0.5 and no terminal gap penalty. The alignments were used to establish residue correspondence, calculate sequence identity and coverage, and identify substitutions, insertions, deletions and terminal extensions. Where available, the deposited sequence was also compared with its associated UniProt reference to distinguish differences relative to the query from differences relative to the annotated protein sequence.

The catalogue was constructed at the level of individual protein chains, retaining the PDB and chain identifiers, polymer-entity identifiers, experimental method, resolution when available, sequence and coverage information, and annotations of mutations and associated molecular components. Coordinates from the first deposited model were used to determine the observed sequence coverage and the fraction of UniProt residues with resolved C*α* atoms. Non-polymeric and branched components were extracted from the mmCIF records; non-water components within 4.5 Å of the target chain, based on the minimum heavy-atom distance, were annotated as contacting the protein. These annotations provide information about the experimental molecular environment without necessarily establishing that a component is a biologically relevant ligand. The catalogue was subsequently filtered at the chain level. Chains containing an additional, non-reference segment longer than 30 consecutive amino acids were excluded if that segment contained at least one resolved non-hydrogen atom with positive occupancy. Unresolved additional segments and shorter extensions were retained. Fusion and chimeric constructs were flagged for inspection rather than excluded solely on the basis of their annotated molecular description. The full and curated catalogues, residue mappings, coverage information and reasons for exclusion were retained for traceability. Additional manual exclusions could be specified before downstream analysis.

### Generation and integration of AI-based conformational ensembles

The workflow integrates conformational ensembles generated using BioEmu (8), AlphaFlow and ESMFlow (7), including their MD- and PDB-trained variants, BioEmu2 (11) and Boltz-2 (10). The same UniProt reference sequence is used as input for the sequence-based generation methods. Each production run is indexed separately according to its generator, model variant, molecular composition and conditioning strategy. BioEmu and BioEmu2 outputs are imported as XTC coordinate files with the corresponding topology, AlphaFlow and ESMFlow outputs as individual PDB structures, and Boltz-2 predictions as individual mmCIF files. Trajectory-format coordinates are processed using MDTraj (25). Generated samples are treated as structural ensembles, without assuming that their ordering represents a time-resolved molecular dynamics trajectory.

For comparative analysis, the number of structures imported from each run is configurable. In the analysis configuration used here, up to 100 samples per run were selected at evenly spaced indices. Only structures satisfying the residue-mapping, coordinate-coverage and geometrical quality criteria described below were retained. The final number of analysed conformations may therefore differ between runs.

### Preparation of ligand-bound ensembles

The workflow includes a preparation module for generating ligand-bound conformational ensembles with BioEmu2 and Boltz-2. Molecular components are extracted from selected experimental structures and listed together with their chemical identifiers, chain information, available chemical descriptors and spatial association with the target protein. Users may select one or several experimentally observed components or provide additional ligands independently of a PDB entry, using a Chemical Component Dictionary (CCD) code, SMILES or InChI. Additional protein or peptide partners may also be specified by sequence during system preparation.

For contact-conditioned generation, candidate protein–ligand interactions are automatically identified from an experimentally determined complex based on a heavy-atom distance cutoff of 4.5 Å. Experimentally observed residues are mapped onto the UniProt reference, and candidate contacts are restricted to residues whose identity matches the reference sequence. Contacts are prioritised by increasing interatomic distance, selecting up to eight suggestions per molecular component by default and avoiding repeated target residues. The corresponding conditioning distances are calculated between the protein C*α* atom and the ligand atom (or between C*α* atoms for protein partners); an upper-distance bound is proposed by adding 1 Å to the experimental distance. Suggested contacts are exported for manual review and can be inspected using a three-dimensional representation of the experimental complex. Only reviewed and explicitly approved contacts, or manually specified contacts, are included in the conditioned predictions.

For each selected molecular composition, two ligand-bound prediction conditions can be generated: (i) an unconstrained condition (Holo-U), in which the protein and ligand are supplied without explicit contact constraints, and (ii) a constrained condition (Holo-C), in which the same molecular components are supplied together with the selected contact information. These ensembles are compared with the ligand-free ensemble (Apo) generated from the same reference sequence. In the AdK case study, the inhibitor AP5A (CCD code AP5) was selected using the experimentally determined complex 1AKE as the source for candidate protein–ligand contacts.

Model-specific YAML input files and SLURM scripts are generated automatically for GPU inference. BioEmu2 uses its ensemble-sampling interface, whereas Boltz-2 uses its diffusion-based structure prediction interface. For Boltz-2, experimentally derived contact bounds are translated into the model’s token-level proximity specifications rather than interpreted as identical atom-specific restraints across the two generators. The number of requested samples and model-specific inference parameters are configurable. The molecular composition, approved contacts, input files, job identifiers and available output samples are recorded.

### Structural alignment, clustering and identification of reference medoids

Structural similarity between experimental conformations and between generated conformations and experimental references is quantified using TM-align (20). The input structures contain the same set of mapped C*α* positions. TM-align is allowed to optimise the structural alignment, and the TM-score is normalised by the length of the experimental reference structure used in the comparison.

For clustering, pairwise C*α* root-mean-square deviations (RMSDs) are calculated between experimental structures following optimal rigid-body least-squares superposition of corresponding residues. The experimental structure minimising the summed pairwise RMSD is selected as the common alignment reference. Principal component analysis (PCA) is performed on the resulting aligned Cartesian coordinates, retaining up to five principal components for clustering. Agglomerative hierarchical clustering with Ward linkage (26) is subsequently applied in the reduced-dimensional space.

By default, the number of conformational clusters is selected by maximising the mean silhouette score among admissible solutions comprising two to six clusters (27). A single cluster is retained if no valid multi-cluster solution is obtained. The number of clusters or externally defined cluster labels may also be specified. Ligand, mutation and functional-state annotations are not used in the default clustering procedure. For each conformational cluster, the medoid is defined as the experimental structure minimising the sum of pairwise RMSDs to the remaining members of that cluster. The selected medoids provide representative experimentally observed conformations for structural comparison, interpretation of conformational changes and visualisation.

### Comparative structural characterisation of experimental and AI-generated ensembles

#### Intra-ensemble structural variability

Global conformational diversity is quantified by the distribution of pairwise C*α* RMSDs within each experimental or generated ensemble. For every pair, RMSD is calculated over the common mapped residue positions following optimal least-squares rigid-body superposition. Up to 20,000 unique structure pairs per ensemble are evaluated. The resulting RMSD distributions are displayed as violin plots, providing a common measure of the structural dispersion of ensembles generated using different models or conditioning strategies.

#### Residue-level structural variability

To characterise local structural variability while reducing the influence of large-scale rigid-body domain movements on the alignment, a stable structural core is first identified from the experimental medoids. Experimental structures are iteratively superposed against an experimental medoid, selecting the 40% of residues exhibiting the lowest dispersion among the experimental cluster medoids. Four iterations are used to refine the alignment subset; in a single-cluster analysis, all corresponding residues are retained. The resulting stable core is used for the superposition of the experimental and generated structures onto a common experimental reference.

The root-mean-square fluctuation (RMSF) of residue *i* across an ensemble of *N* aligned conformations is calculated as

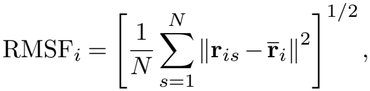

where **r**_*is*_ is the C*α* position of residue *i* in conformation *s* and 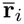 is its mean position across the ensemble. RMSF profiles are expressed in the common UniProt residue numbering and are calculated independently for each ensemble.

Potential mobile regions are additionally identified from the structural differences between experimental medoids. Residues outside the stable core are selected on the basis of their displacement amplitudes (upper quartile and at least 1 Å by default). A spatial graph connects selected residues whose minimum inter-residue distance is at most 12 Å, whose inter-residue distance changes by no more than 1.5 Å between medoids and whose displacement directions have a cosine similarity of at least 0.30. Connected components containing at least six residues are retained as candidate mobile regions and displayed alongside the RMSF profiles. These analyses quantify structural dispersion and potential collective rearrangements, rather than directly measuring time-dependent fluctuations.

#### Structural similarity to experimental conformations

For each generated ensemble, the mean TM-score is calculated separately for every experimental structure. Given an ensemble *E* containing *N*_*E*_ generated conformations and an experimental reference *P*_*j*_, the mean similarity is defined as

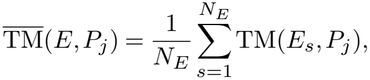

where TM(*E*_*s*_, *P*_*j*_) denotes the TM-score calculated using TM-align and normalised by the experimental reference length. The resulting values are represented as a heatmap in which rows correspond to generated ensembles and columns to individual PDB structures. Experimental structures are grouped by their conformational cluster and ordered within each cluster according to their TM-score to the corresponding medoid. Cluster-specific mean similarities, overall and cluster-balanced averages, and differences between cluster means can be calculated to compare the conformational preferences of the generated ensembles. The heatmap uses a display scale of 0.5–1.0; this is a visualisation choice and not an additional sample-selection criterion.

### Interactive mapping of the conformational landscape

Principal component analysis (PCA) is performed on the Cartesian coordinates of the C*α* atoms following structural superposition on the common experimental stable core. PCA is fitted exclusively to the experimental PDB structures, and all AI-generated conformations are subsequently projected onto the first two experimental principal components. In this way, the generated ensembles do not influence the definition of the reference axes, allowing direct comparison of different generators, ligand-free and ligand-bound ensembles, and constrained and unconstrained prediction conditions within a common experimentally defined conformational space. The variance explained by each principal component refers exclusively to the experimental fitting set. PCA is implemented using scikit-learn (28).

Individual conformations are displayed as points, distinguished by model, ligand and conditioning status or by experimental cluster. Experimental medoids are highlighted as structural references. The spatial extent of each generated ensemble can be visualised using covariance-based ellipses (90% nominal bivariate normal mass) or two-dimensional kernel density estimates with nested highest-density regions containing approximately 25, 50, 75 and 90% of the estimated projected density. These representations describe the distribution of the available structural samples and are not interpreted as free-energy surfaces or thermodynamic equilibrium populations.

The Conformational Atlas is exported as an interactive HTML report. Individual ensembles can be displayed or hidden to facilitate specific comparisons, including Apo, Holo-U and Holo-C ensembles generated with the same model. Selecting a point in the conformational map opens the corresponding three-dimensional C*α* representation and available structural annotations, including the PDB entry, chain, sequence identity and ligand information for experimental structures. Configurations, filtering decisions, residue mappings, sample identifiers and quantitative analyses are retained in machine-readable outputs to ensure traceability and support reproducible comparisons.

## Conclusions and future perspectives

The rapid development of AI-based methods for protein conformational ensemble generation highlights the need for standardized approaches to analyse, compare and interpret their outputs. The workflow presented here addresses this need by providing a unified and modular framework in which experimentally determined structures and AI-generated conformational ensembles can be systematically integrated and analysed. By combining quantitative structural descriptors with interactive low-dimensional representations, the Conformational Atlas facilitates the extraction of biologically relevant information on protein conformational variability and dynamics. Its modular architecture also allows newly developed ensemble generation methods to be integrated as they become available.

Future developments will focus on extending the workflow, currently designed for monomeric proteins, to dimeric and higher-order oligomeric assemblies, enabling the investigation of conformational rearrangements involving multiple protein subunits and their interaction interfaces.

Furthermore, the ability of the Conformational Atlas to capture differences in the conformational landscape associated with the presence of specific ligands opens new opportunities for its integration with molecular docking and virtual screening approaches. Rather than focusing exclusively on binding affinity, such an integrated framework could support the identification and prioritization of molecules based on their potential to modulate protein conformational states, extending the applicability of the workflow to structure-based drug discovery.

An important consideration is the potential overlap between the experimental structures used as references in the present analysis and those included in the training datasets of the generative models. Future studies should therefore assess the predictive capabilities of these methods on independent systems and protein–ligand complexes not previously encountered during training. In this context, complementary experimental studies would be particularly valuable both for validating the predicted conformational rearrangements and for expanding the availability of independent structural and biophysical data.

## Acknowledgements

This work was supported by the Italian Ministry of University and Research through the project “The Italian Network of Biobanks and Biomolecular Resources (BBMRI-it)” (M.M.).

## Code and Data Availability

The source code of the Conformational Atlas workflow, together with the configuration files and data supporting the results presented in this study, is publicly available on Zenodo at https://doi.org/INSERT_DOI. The interactive Conformational Atlas generated for the adenylate kinase case study is also included in the repository.

